# Transcriptomic and genomic evidence is consistent with a putative S-RNase-based gametophytic self-incompatibility system in *Spondias tuberosa*

**DOI:** 10.64898/2026.12.15.774189

**Authors:** Dayane Kelly da Silva, André Marques, Cicero Almeida

## Abstract

Self-incompatibility (SI) is an important reproductive mechanism that promotes outcrossing in flowering plants, but its molecular basis remains poorly characterized in many tropical species. *Spondias tuberosa*, a native species of the Brazilian Caatinga, exhibits reproductive evidence consistent with self-incompatibility, although the genetic and molecular mechanisms underlying pollen rejection remain unknown. Here, we investigated the transcriptional landscape of *S. tuberosa* pollen to identify molecular components potentially associated with gametophytic self-incompatibility (GSI). Single-nucleus RNA sequencing was performed using 10x Genomics technology, and 11,551 pollen nuclei were retained after quality control. Unsupervised clustering identified 14 transcriptional clusters, which were described using the functions of their top marker genes. Trajectory inference (Monocle3) did not establish a developmental order of the clusters. The discrete cluster 12 (180 nuclei; 1.6%) showed enriched expression of candidate genes selected a priori, namely pollen-expressed F-box/SLF-related genes and components of the SCF ubiquitin-ligase complex, including SKP1, CUL1, and RBX1. Genomic analysis further identified a putative S-locus on chromosome 3 containing a putative S-RNase gene flanked by ten F-box-related genes, including SLF8 and SLF9. A phylogeny of RNase T2 proteins placed the S-RNase candidate in a major clade that also contains known S-RNases, although the deep nodes had low support. Together, these transcriptomic and genomic patterns are consistent with an S-RNase-mediated GSI system in *S. tuberosa*, providing molecular evidence for candidate components of the male SI response and a framework for further functional validation.

## Introduction

Self-incompatibility (SI) is a genetic mechanism of pollen recognition and rejection in angiosperms that prevents self-fertilization and favors outcrossing, thereby contributing to the maintenance of genetic diversity and the reduction of inbreeding effects (Zhang et al. 2024; Xue 2025). Genetically, SI systems can be classified into two homomorphic types, gametophytic self-incompatibility (GSI) and sporophytic self-incompatibility (SSI), and into heteromorphic systems (heteromorphic self-incompatibility, HSI), characterized by morphological differences between floral morphs, as observed in heterostyly. In GSI, pollen compatibility phenotype is determined by the haploid genotype of the male gametophyte, whereas in SSI pollen specificity is determined by the genotype of the sporophyte that produced it, frequently involving dominance relationships among S-haplotypes (Coulibaly et al. 2024; Xue 2025).

In S-RNase-mediated GSI systems, recognition specificity is determined by the S-locus, a highly polymorphic region containing determinants expressed in both the pistil and the pollen. The female component is represented by the S-RNase, a T2-type ribonuclease expressed in stylar tissue, whereas the male component consists of proteins of the S-locus F-box (SLF) family, responsible for recognizing S-RNases present in the pollen tube (Xue 2025). During pollination, S-RNases present in stylar tissue are internalized by pollen tubes. In a compatible interaction, pollen SLF proteins participate in the assembly of SCF complexes (Skp1/Cullin1/F-box), which recognize non-self S-RNases and promote their polyubiquitination, targeting them for degradation by the 26S proteasome. In this way, the cytotoxic activity of non-self S-RNases is neutralized, allowing pollen-tube growth and fertilization to proceed. In contrast, when pollen carries the same S-specificity present in the pistil, the corresponding S-RNase escapes degradation and remains functional in the pollen-tube cytoplasm, promoting cellular changes that culminate in the arrest of pollen-tube growth (Coulibaly et al. 2024; Zhang et al. 2024; Xue 2025).

Despite advances in the genetic and molecular characterization of self-incompatibility systems across different angiosperm lineages, SI mechanisms remain poorly explored in many tropical species, particularly in native species of ecological, cultural, and economic importance. In this context, *Spondias tuberosa* Arruda, a species native and endemic to the Brazilian Caatinga (Balbino et al. 2018), exhibits reproductive characteristics that make the investigation of its sexual compatibility mechanisms relevant. S-RNase-based GSI is probably ancestral in the core eudicots (Igic and Kohn 2001; Zhao et al. 2022) and has been characterized at the genomic level in *Citrus* (Rutaceae), which, like the Anacardiaceae, belongs to the order Sapindales (Liang et al. 2020; Hu et al. 2025). The species has an andromonoecious reproductive system, with hermaphroditic and staminate flowers occurring on the same inflorescence, with approximately 40% of flowers being hermaphroditic and 60% staminate (Nadia et al. 2007).

Reproductive biology studies have reported low natural fruit set, with only 0.58% of evaluated flowers producing fruit, whereas manual pollination experiments showed a complete absence of fruit formation following self-pollination and greater reproductive success following cross-pollination, with approximately 22% fruit set (Leite 2006). These results are consistent with the occurrence of self-incompatibility in *S. tuberosa* and suggest a dependence on cross-fertilization for the sexual reproduction of the species. However, despite this phenotypic evidence, the genetic and molecular mechanism responsible for self-pollen rejection in *S. tuberosa* remains unknown. The absence of studies characterizing the molecular determinants of SI in this species represents an important gap, particularly considering recent advances in the genomic characterization of *S. tuberosa*. In this context, we hypothesized that the species possesses a gametophytic self-incompatibility (GSI) system. To investigate this hypothesis, we performed single-nucleus RNA sequencing of pollen to assess the expression of candidate genes associated with the male component of self-incompatibility and examined the genomic organization of a putative S-locus on chromosome 3.

## Materials and Methods

### Pollen nuclei isolation, 10x Genomics scRNA-seq library preparation and sequencing

The experimental workflow followed the protocol described by Campoy et al. (2020), with minor modifications. Anthers were collected from fully mature flowers of a single plant and immersed in a buffer formulated for pollen from woody species (Loureiro et al. 2007) to release pollen grains. Pollen nuclei were isolated using a modified mechanical disruption procedure. Briefly, the pollen suspension was initially passed through a 100-µm mesh for pre-filtration, after which pollen grains were mechanically disrupted by pressing the suspension through a 30-µm mesh (CellTrics). The released nuclei were collected in pollen buffer and stained with DAPI (4′,6-diamidino-2-phenylindole; final concentration, 1 µg mL⁻¹). Pollen was obtained from fully mature flowers without controlled pollination or bagging. Because the flowers are hermaphroditic, the sample may include pollen grains at different stages, some of which may have contacted the stigma or started to germinate in vivo; the pollen was not germinated in vitro, and the self or non-self status of the sampled grains is unknown. Therefore, no cluster could be assigned to a pollen-tube or pistil-interaction stage by direct observation. Access to the genetic heritage of *S. tuberosa* was registered in the Brazilian National System for the Management of Genetic Heritage and Associated Traditional Knowledge (SisGen; registration A68F027).

DAPI-positive nuclei were sorted using a BD FACSAria Fusion flow cytometer equipped with a 70-µm nozzle and operated at a sheath pressure of 483 kPa. The nuclei were collected into 23 µL of sheath fluid and subsequently loaded onto a 10x Genomics Chromium Controller following the manufacturer’s instructions. Single-nucleus RNA-seq libraries were prepared using the Chromium Single Cell 5′ Gene Expression workflow (10x Genomics). Libraries were sequenced on an Illumina NovaSeq platform using paired-end sequencing (read 1 and read 2 of different lengths), generating 467,663,805 reads and a total output of 49.1 Gb.

### Genome annotation

The haplotype 1 genome assembly of *Spondias tuberosa* was downloaded from NCBI (BioProject ID PRJNA935689). Gene prediction was performed using Helixer (Holst et al. 2023). To identify additional transcript models not represented in the initial annotation, a genome-guided transcript assembly was performed using StringTie (Pertea et al. 2015). Briefly, sequencing reads were aligned to the *S. tuberosa* genome using the Helixer-derived gene annotation as the reference annotation within the Cell Ranger pipeline (v5; 10x Genomics; Zheng et al. 2017). The resulting BAM files were subsequently used as input for StringTie to reconstruct transcript models. The resulting transcript models were combined with the initial Helixer annotation, generating an updated gene set comprising 28,285 gene models, including 23,889 predicted by Helixer and 4,396 additional models identified using StringTie. The updated annotation was subsequently used to generate a new Cell Ranger reference and perform transcript quantification.

Annotation completeness was assessed using BUSCO v5 (Manni et al. 2021), using the viridiplantae lineage dataset, and resulted in 98.3% complete BUSCOs. Functional annotation was performed using BLASTx searches against the NCBI non-redundant (nr) protein database. Protein domains were identified using InterProScan (Blum et al. 2021), and Gene Ontology (GO) terms were assigned using Blast2GO (Conesa et al. 2005).

### scRNA-seq preprocessing, normalization and clustering

Expression matrices generated by Cell Ranger were analyzed in R (v4.6.1) using Seurat (v5.6.0; SeuratObject v5.4.0; Satija et al. 2015; Stuart et al. 2019; Hao et al. 2024). Seurat objects were generated using CreateSeuratObject, with genes detected in at least three nuclei retained (min.cells = 3) and a minimum of 200 detected features per nucleus (min.features = 200). Quality control was subsequently performed by retaining nuclei with more than 200 and fewer than 2,500 detected genes and less than 5% mitochondrial transcript content.

The expression matrix was normalized using the default NormalizeData function in Seurat. Highly variable genes were identified using the variance-stabilizing transformation (vst) method, with the 2,000 most variable genes retained for downstream analyses. The expression values were subsequently scaled using ScaleData, and principal component analysis (PCA) was performed using the identified highly variable genes.

A shared nearest-neighbor graph was constructed using the first 10 principal components (dims = 1:10) with FindNeighbors, followed by graph-based clustering using FindClusters with a resolution parameter of 0.5. Transcriptional profiles were visualized using Uniform Manifold Approximation and Projection (UMAP), based on the first 30 principal components (dims = 1:30). The resulting transcriptional clusters were subsequently characterized based on differentially expressed marker genes and functional annotations. The UMAP embedding (30 principal components) was used for visualization only; cluster assignments were derived from the graph built on the first 10 principal components. To explore whether the clusters could be arranged along a continuous trajectory, Monocle3 (v1.4.29; Cao et al. 2019; learn_graph with use_partition = FALSE; root defined at cluster 0, the largest cluster) was run on the UMAP embedding of all 14 clusters. Pseudotime was summarized as the median per cluster and interpreted only descriptively; it was not used to order or classify the clusters. Doublets were identified with scDblFinder (v1.26.9; Germain et al. 2022) in cluster-aware mode (using the 14 clusters), and ambient RNA contamination was estimated with decontX (celda v1.28.0; Yang et al. 2020). Both metrics were used as diagnostics, and the main analyses were not restricted to singlets. To test the robustness of the clusters, all predicted doublets were removed and normalization, selection of 2,000 variable genes (vst), scaling, PCA, graph construction (dims = 1:10), clustering (resolution = 0.5), and UMAP (dims = 1:30) were repeated with the same parameters. The marker signatures of clusters 1, 4, and 11 were evaluated with AddModuleScore using the top 25 marker genes of each of these clusters, and the detection of candidate genes (proportion of nuclei with at least one UMI) was compared between nuclei of cluster 12 and all other nuclei with Fisher’s exact test. Because cluster 12 had a higher median UMI count, candidate-gene detection was also modeled with logistic regression including log(nUMI) as a covariate and compared with nuclei of other clusters whose UMI counts fell within the 10th–90th percentile range of cluster 12. To test whether the clusters were driven by ambient RNA, normalization, selection of variable genes, scaling, PCA, graph construction (dims = 1:10), clustering (resolution = 0.5), and UMAP (dims = 1:30) were repeated on decontX-corrected counts, and agreement with the original clusters was measured with the adjusted Rand index.

### Identification of marker genes

Following transcriptional cluster identification, marker genes were identified for each cluster using differential expression analysis. Markers of each cluster were identified against all other nuclei with the FindMarkers function in Seurat (Wilcoxon rank-sum test, the default; only.pos = TRUE; min.pct = 0.25, i.e., genes detected in at least 25% of the nuclei of either group; logfc.threshold = 0.25). For each cluster, up to 100 genes with the highest average log2 fold change were selected; clusters with fewer than 100 genes meeting these thresholds contributed fewer genes (1,244 genes in total; Supplementary Table 1). These marker sets were subsequently used to characterize cluster-specific transcriptional profiles and for downstream functional annotation. The candidate genes associated with S-RNase-based GSI (S-RNase, F-box/SLF genes, SKP1, CUL1, and RBX1) were not selected from these lists; they were chosen a priori from their annotation and genomic position, and none of them was among the top-100 marker genes of any cluster. Their expression across clusters was evaluated separately (Fig. 2).

**Figure 1.**
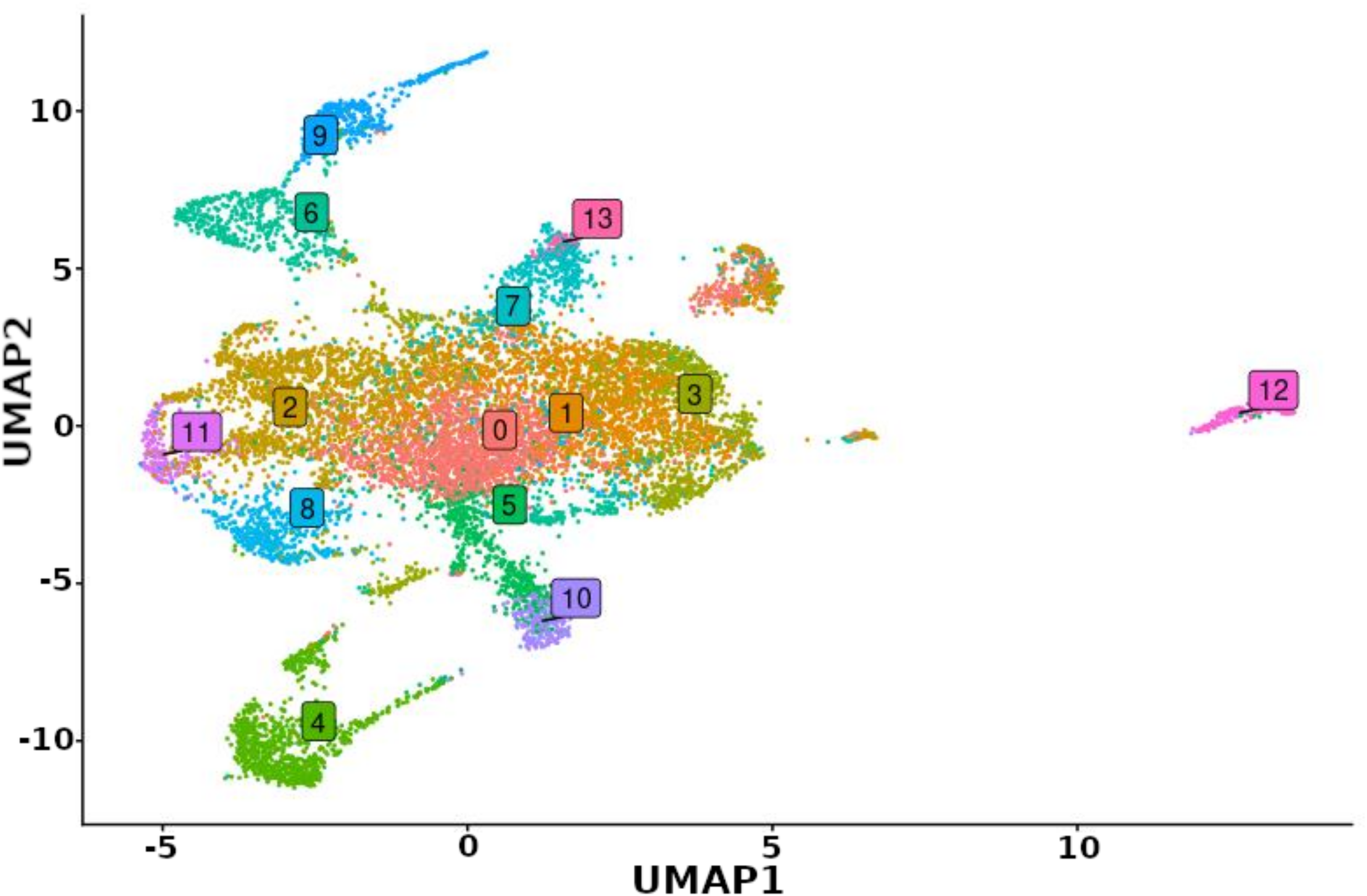
Transcriptional landscape of *Spondias tuberosa* pollen nuclei. UMAP showing 11,551 pollen nuclei grouped into 14 transcriptional clusters (graph-based clustering, resolution 0.5). Clusters are identified by number; the functions of their top marker genes are given in Supplementary Tables 1 and 2.

**Figure 2.**
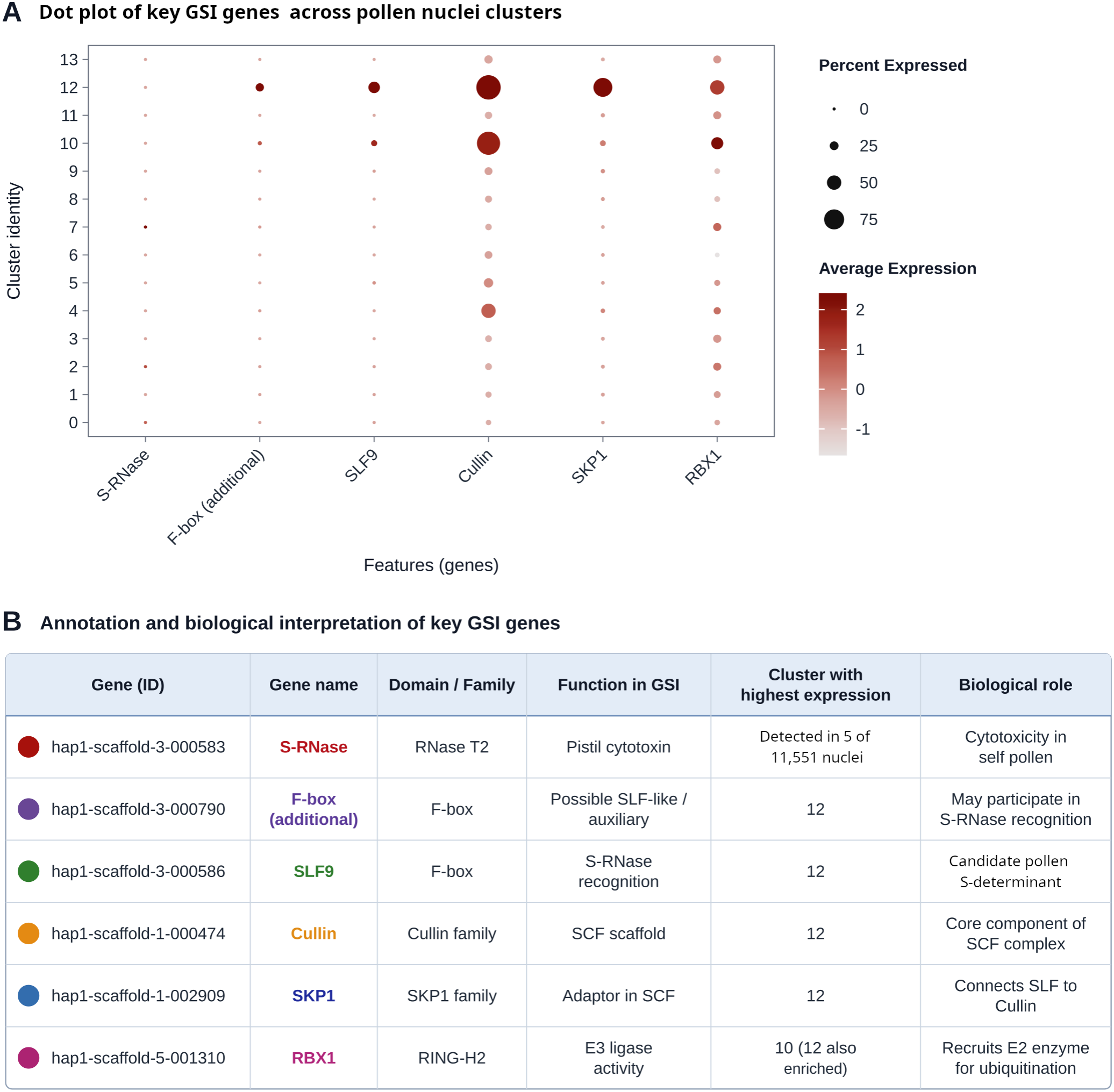
Candidate genes associated with gametophytic self-incompatibility in *Spondias tuberosa*. (A) Expression of candidate GSI-associated genes across all 14 clusters. Dot size indicates the percentage of nuclei expressing each gene and color indicates average expression, scaled across clusters (z-score, capped at 2.5). (B) Functional annotation of the candidate genes and the cluster with the highest expression. The figure was prepared with AI assistance from the authors’ data (see the declaration on generative AI).

### Functional annotation of marker genes

Functional annotation of marker genes was performed using Blast2GO and InterProScan, allowing the assignment of molecular functions, biological processes, cellular components, and protein domains (Conesa et al. 2005; Jones et al. 2014). The resulting functional annotations were used to describe the clusters according to their predominant biological processes; they were not used to infer the order of the clusters. GO terms enriched in the top-marker list of each cluster were identified with one-sided Fisher’s exact tests, comparing each list with the pooled lists of the other clusters (terms assigned to at least three genes of the cluster; Benjamini–Hochberg correction over 117 tests; Supplementary Table 2). Because this background consists of top-marker genes and not of the whole genome, enrichment is relative and descriptive.

### Genomic identification of the S-locus region

Based on the expression analysis, chromosome 3 was identified as the chromosome harboring genes associated with the putative S-locus. The chromosome 3 sequence was therefore extracted from the *S. tuberosa* haplotype 1 genome assembly and examined in Geneious R9 (Kearse et al. 2012). The functional annotation of the genes located on this chromosome was inspected to identify genes associated with the S-locus. The genomic positions of the annotated S-locus-associated genes were subsequently used to define the putative S-locus region: a 500-kb window (17,760,000–18,260,000 bp) containing the S-RNase gene (hap1_scaffold_3_000583) and the F-box-related genes was examined. All 33 gene models within this window (17 predicted by Helixer and 16 by StringTie) were extracted with their coordinates, strand, and functional annotation (Supplementary Fig. 1; Supplementary Table 3). Genes were classified as S-RNase, SLF, other F-box (including S-locus F-box) genes, or other genes according to their BLASTx best hit and InterProScan annotation, and their positions were plotted to scale (Fig. 3).

**Figure 3.**
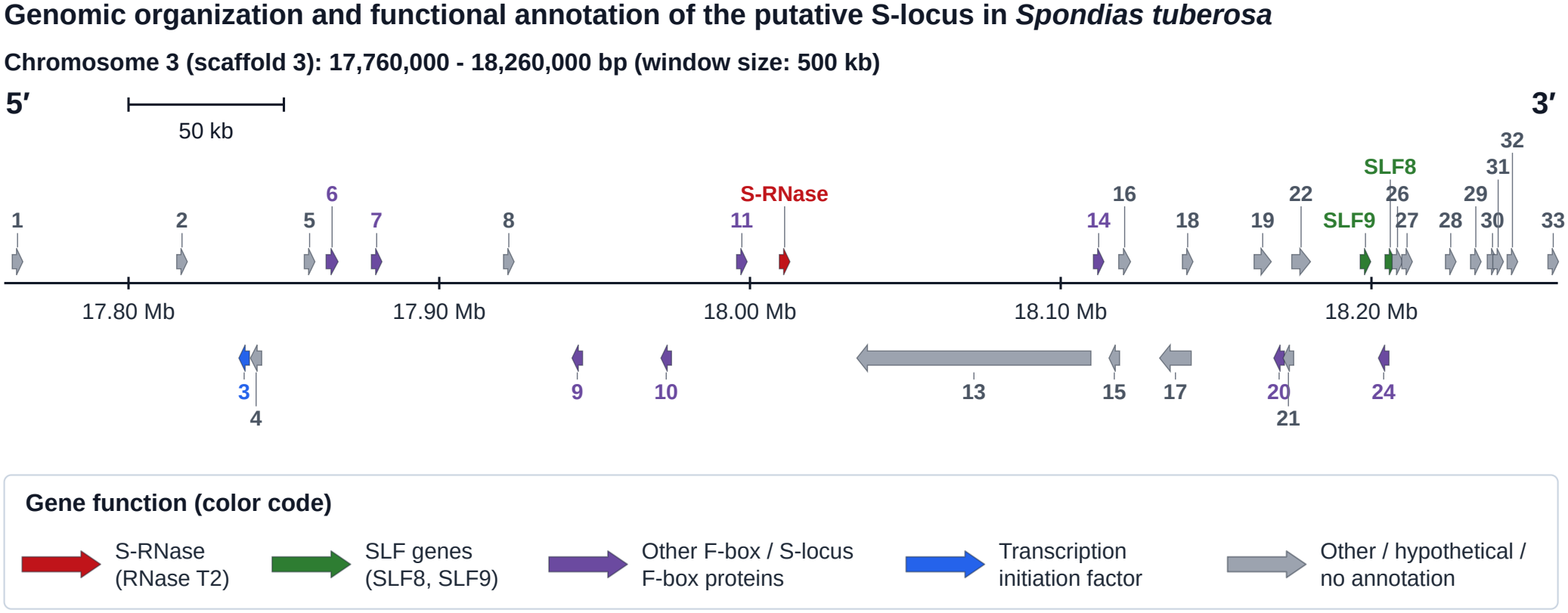
Genomic organization of the putative S-locus on chromosome 3 of *Spondias tuberosa*. Genes are drawn to scale along a 500-kb window (17.76–18.26 Mb; 5′ to 3′). Arrows indicate the direction of transcription (+ strand above and − strand below the axis) and colors indicate gene function: S-RNase (red), SLF genes (SLF8 and SLF9; green), other F-box and S-locus F-box proteins (purple), transcription initiation factor (blue), and other, hypothetical, or unannotated genes (gray). SLF8 and SLF9 are named by their best BLASTx hit. The figure was prepared with AI assistance from the authors’ data (see the declaration on generative AI).

To evaluate the identity of the S-RNase candidate independently of its annotation, RNase T2 genes were searched in the Helixer-predicted proteomes of haplotypes 1 and 2 with HMMER (hmmsearch; Eddy 2011) and the Pfam RNase T2 profile (PF00445; Mistry et al. 2021; E-value ≤ 1 × 10⁻⁵). Proteins of 150–450 amino acids were combined with 90 reference proteins with the RNase T2 domain (PF00445) from UniProt (The UniProt Consortium 2025), representing *Citrus*; other Sapindales: Pistacia, Acer, Dipteronia, Xanthoceras, and Melia; Pyrus; Nicotiana, Petunia, and Solanum; Antirrhinum and Penstemon; Oryza sativa; and the fungal outgroups Aspergillus oryzae and Rhizopus niveus. Identical sequences were removed, and the set (107 sequences) was aligned with MAFFT (Katoh and Standley 2013) and trimmed with trimAl (Capella-Gutiérrez et al. 2009) (gappyout; 183 sites). A maximum-likelihood tree was inferred with IQ-TREE 2 (v2.0.7; Minh et al. 2020; WAG+R4 selected by ModelFinder under BIC, Kalyaanamoorthy et al. 2017; 1,000 ultrafast bootstrap replicates, UFBoot, Hoang et al. 2018, and SH-aLRT, Guindon et al. 2010) and rooted on the fungal sequences. Pairwise amino acid identities were calculated from the untrimmed alignment. The alignment, the tree file, and the IQ-TREE report are provided as Supplementary Data 1, and the analysis scripts as Supplementary Data 2.

## Results

### Sequencing and quality of scRNA-seq data

A total of 467,663,805 sequencing reads were generated, of which 85.1% were mapped to the *Spondias tuberosa* haplotype 1 genome assembly. Following quality control and filtering in Seurat, 11,551 pollen nuclei were retained for downstream analyses. The retained nuclei showed a mean of 790 detected genes and 2,778 UMIs per nucleus. Across the dataset, 21,757 genes were detected in at least one nucleus, representing approximately 76.9% of the 28,285 genes included in the reference gene annotation. scDblFinder predicted 1,415 doublets (12.3% of nuclei; 1.3–27.9% per cluster), and the median ambient RNA contamination estimated by decontX ranged from 6.7% to 72.3% across clusters (Supplementary Fig. 2A; Supplementary Table 4).

### Transcriptional heterogeneity of *S. tuberosa* pollen nuclei

Single-nucleus RNA sequencing revealed substantial transcriptional heterogeneity among *Spondias tuberosa* pollen nuclei. The 11,551 retained nuclei were resolved into 14 transcriptional clusters using graph-based clustering. UMAP visualization showed distinct clusters (Fig. 1). The functions of the top marker genes (Supplementary Table 1) described some clusters clearly and others not at all. Cluster 2 was enriched in translation-related genes (15 genes annotated as structural constituents of the ribosome; FDR = 5 × 10⁻¹²), cluster 12 in genes of ion transport and the endomembrane system (cation/H⁺ antiporters; FDR = 7 × 10⁻⁴ for regulation of pH), cluster 1 in transcription factors (7 genes; FDR = 6 × 10⁻³), and clusters 5 and 10 in glucan endo-1,3-β-glucosidases (FDR = 0.005 and 0.006); cluster 7 contained metallothioneins and heat-shock proteins (Supplementary Table 2). Among the highest-ranked markers, cluster 4 included cell-cycle and gamete-associated genes (RWP-RK domain proteins, GAMETE EXPRESSED 2 and 3, cyclin-B3, and CDC20), cluster 10 a pollen receptor-like kinase (ANXUR1) and cell-wall genes (COBRA-like and fasciclin-like arabinogalactan proteins), and cluster 11 lipid- and cuticle-associated genes (GDSL esterases, lipid-transfer proteins, and CER proteins). For the remaining clusters the lists showed no dominant functional theme. Clusters 0 and 5 had only 7 and 37 genes passing the marker thresholds, so their descriptions are less informative.

Cluster 12 (180 nuclei, 1.6% of the dataset) was a discrete cluster. None of the candidate GSI genes analyzed below was among its top-100 markers, which were enriched in ion transport and endomembrane genes; it was examined further because the candidate-gene analysis pointed to it. Of the 180 nuclei in cluster 12, 24.4% were predicted doublets (12.3% overall), its median ambient RNA contamination was 6.9% (among the lowest of all clusters), and it lacked the marker signatures of clusters 1, 4, and 11 (Supplementary Fig. 2A,B; Supplementary Table 4). Cluster 12 had a higher median UMI count (5,494) than the dataset (2,200), but its enrichment persisted after controlling for depth: detection in cluster 12 versus nuclei of other clusters with similar UMI counts was 37.2% versus 0.7% for SLF9, 22.8% versus 0.3% for the additional F-box gene, 70.0% versus 3.8% for SKP1, 94.4% versus 23.2% for CUL1, and 50.0% versus 21.0% for RBX1, with adjusted odds ratios of 41–49 for the first four genes and 2.8 for RBX1 (logistic regression with log(nUMI); all P < 1 × 10⁻⁹; Supplementary Table 5A). Re-clustering of decontX-corrected counts yielded 10 clusters (adjusted Rand index = 0.66 relative to the original clusters). Cluster 12 was recovered intact (180 of 180 nuclei; 100% precision), as were clusters 4 and 8 (recall ≥ 98%; precision 100%), whereas five pairs of clusters merged (1 with 3, 2 with 11, 5 with 10, 6 with 9, and 7 with 13), so the distinctions within these pairs are not robust to ambient RNA correction at the resolution used (Supplementary Table 5B). After removal of all predicted doublets and re-clustering, a cluster composed exclusively of original cluster 12 nuclei (n = 124; 91.2% of the 136 predicted singlets of cluster 12) was recovered (Supplementary Fig. 2C; Supplementary Table 4).

### Trajectory inference does not establish an order of the clusters

The functions of the top marker genes describe the clusters but do not define their sequence: only a few clusters showed a clear functional theme, and the descriptions of the others overlapped (Supplementary Tables 1 and 2). We therefore did not assign the clusters to developmental phases. As an exploratory analysis, Monocle3 was run on the UMAP embedding of all 14 clusters with the root set at cluster 0 (Supplementary Fig. 3).

In Monocle3, median pseudotime was lowest in clusters 0, 1, 2, 3, 6, 8, and 9, intermediate in clusters 5 and 7, and highest in clusters 4, 11, 13, and 10, with cluster 12 far above all others (Supplementary Fig. 3). However, cluster 12 forms a separate island attached to the edge of the main cloud by a single long edge (not through cluster 10), so its maximal pseudotime is expected by construction, and the pseudotime distributions of the other clusters overlapped broadly. Trajectory inference therefore does not establish a developmental order of the clusters, and cluster 12 is treated here as a discrete cluster. Its separation from all other nuclei is consistent with a distinct population.

### Expression of candidate GSI genes and genomic organization of a putative S-locus

To further investigate the molecular basis of self-incompatibility in *Spondias tuberosa*, the expression profiles and genomic organization of candidate genes associated with S-locus-mediated gametophytic self-incompatibility were examined (Figs. 2 and 3). Six candidate genes or gene groups associated with S-RNase-mediated GSI were evaluated (selected a priori and not present among the top-100 markers of any cluster), including S-RNase, an additional F-box gene, SLF9, and three components of the SCF ubiquitin-ligase complex (CUL1, SKP1, and RBX1).

Transcripts of the S-RNase located in the putative S-locus on chromosome 3 (hap1_scaffold_3_000583) were detected in only five of the 11,551 nuclei (0.04%; one in cluster 0, two in cluster 2, and two in cluster 7) and in none of the nuclei of clusters 9 and 12 (Fig. 2A). Given the canonical pistil-specific expression of S-RNase, this signal was not interpreted as evidence of pollen-derived S-RNase expression. In contrast, SLF9, the additional F-box gene (hap1_scaffold_3_000790), and SKP1 were detected predominantly in cluster 12 (Fig. 2A,B). SLF9 was detected in 37.2% of cluster 12 nuclei versus 0.7% of the remaining nuclei (log2 fold change = 4.67, adjusted P < 0.001), the additional F-box gene in 22.8% versus 0.2% (log2 fold change = 5.73), and SKP1 in 70.0% versus 3.4% (log2 fold change = 4.44). CUL1 (94.4% versus 20.1%) and RBX1 (50.0% versus 16.7%) were also enriched in cluster 12 but were more broadly expressed. Both genes were also high in cluster 10 (CUL1, 89.0%; RBX1, 39.6%, with its highest average expression), a cluster in which SLF9 and the additional F-box gene were detected at lower frequencies (12.8% and 4.4%, respectively). These differences were maintained when only predicted singlets were considered (SLF9, 39.0% versus 0.7% in the singlets of the other clusters; additional F-box gene, 25.7% versus 0.2%; SKP1, 75.0% versus 3.0%; Fisher’s exact test, P < 10⁻²⁰ for all five genes), and SLF9 detection was not higher in the predicted doublets of cluster 12 (31.8%) than in its singlets (Supplementary Table 4).

The co-detection of SLF9, the additional F-box gene, CUL1, SKP1, and RBX1 in cluster 12 is consistent with the expression of molecular components associated with the SCF ubiquitin-ligase machinery. This pattern is compatible with a male-component signature associated with S-locus-mediated GSI in *S. tuberosa*.

Genomic analysis further identified a putative S-locus on chromosome 3 (Fig. 3; Supplementary Fig. 1; Supplementary Table 3). The 500-kb window analyzed (17.76–18.26 Mb) contained 33 gene models, of which ten encode F-box-related proteins and one encodes a putative S-RNase (hap1_scaffold_3_000583; 18,010,611–18,011,700 bp, + strand). The F-box-related genes were distributed on both sides of the S-RNase, five upstream (STRG.7479, STRG.7480, hap1_scaffold_3_000790, STRG.7483, and STRG.7484; 17.86–18.00 Mb) and five downstream (STRG.7487, STRG.7493, SLF9, STRG.7498, and SLF8; 18.11–18.21 Mb), together spanning approximately 343 kb and interspersed with genes unrelated to self-incompatibility (Fig. 3). Seven of the ten F-box-related genes were StringTie-derived models that were absent from the initial Helixer annotation. SLF9 (hap1_scaffold_3_000586) and SLF8 (hap1_scaffold_3_000587) were both located downstream of the S-RNase, approximately 186 kb and 194 kb from it, respectively, on the + strand. The organization of this region, together with the transcriptional expression of SLF/F-box and SCF-complex components, supports the hypothesis that *S. tuberosa* possesses a multi-SLF S-locus potentially associated with an S-RNase-mediated gametophytic self-incompatibility system.

To test the identity of the S-RNase candidate independently of its annotation, RNase T2 genes were searched in both haplotypes. Haplotype 1 contained 11 and haplotype 2 contained 10 RNase T2 genes, each distributed over five loci, including two tandem arrays of four genes (scaffolds 2 and 11 of haplotype 1; Supplementary Fig. 4). In a maximum-likelihood tree rooted on fungal RNase T2 proteins, the candidate S-RNase (hap1_scaffold_3_000583) grouped with a single gene of haplotype 2 (hap2_3_000586; UFBoot = 99–100%) and, with SH-aLRT/UFBoot of 95/99, with an RNase T2 of Citrus limon (51.8% amino acid identity to the candidate). These genes belonged to the large clade that also contains the S-RNases of Pyrus, Nicotiana, Petunia, Solanum, and Antirrhinum, and not to the clade that contains the tomato S-like RNases LE and LX and the rice RNases, in which the genes on scaffold 2 of haplotype 1 were found; however, the candidate was not nested within any of the Rosaceae, Solanaceae, or Plantaginaceae S-RNase groups, no RNase T2 of Pistacia (Anacardiaceae) grouped with it, and the deep nodes of the tree had low support (UFBoot 37–79%). The haplotype 1 and haplotype 2 copies of the candidate were 87.9% identical (203 of 231 aligned residues), whereas five other haplotype 1/haplotype 2 pairs of RNase T2 genes were 96.0–99.3% identical (four further pairs, on scaffold 2, were identical); for comparison, the Pyrus S-RNases in the tree were 60–95% identical to each other. Both genes had the same structure, with two exons separated by an 89-bp intron and a coding sequence of 696 bp (231 amino acids), and both lie in the same region of scaffold 3 (17.86 Mb in haplotype 2 and 18.01 Mb in haplotype 1).

## Discussion

### Self-incompatibility in *Spondias tuberosa*

Previous reproductive studies provided phenotypic evidence for self-incompatibility in *Spondias tuberosa*, based primarily on the absence of fruit formation following manual self-pollination and the higher fruit set observed after cross-pollination (Leite 2006; Nadia et al. 2007; Almeida et al. 2011). However, low fruit set can also result from andromonoecy, pollinator limitation, inbreeding depression, or late-acting self-incompatibility, and the available reproductive data were not designed to distinguish among these causes. Thus, these observations alone do not establish the genetic mechanism underlying pollen rejection. In the present study, single-nucleus transcriptomic analysis revealed co-enrichment, in a single cluster, of genes associated with the pollen component of S-RNase-mediated self-incompatibility, which is consistent with the hypothesis of a gametophytic self-incompatibility system in *S. tuberosa*.

The identification of pollen-expressed F-box/SLF-related genes together with SKP1, CUL1, and RBX1 is relevant because these proteins constitute core components of the SCF ubiquitin-ligase machinery proposed to mediate the recognition and degradation of non-self S-RNases in S-RNase-based GSI systems (Qiao et al. 2004; Sijacic et al. 2004; Coulibaly et al. 2024; Zhang et al. 2024; Xue 2025). In this model, SLF proteins function as substrate-recognition components of SCF complexes, promoting the ubiquitination of non-self S-RNases and their subsequent degradation through the 26S proteasome pathway, thereby allowing compatible pollen-tube growth (Qiao et al. 2004; Zhang et al. 2024).

Multiple pollen-expressed SLF paralogs have been identified in S-RNase-based SI systems, and functional studies indicate that these proteins can act cooperatively to determine pollen specificity by collectively recognizing and detoxifying non-self S-RNases (Kubo et al. 2010; Sun et al. 2018). In particular, the S-locus of several representative species contains a single pistil-expressed S-RNase gene associated with a cluster of multiple pollen-expressed SLF genes, supporting a molecular architecture based on collaborative recognition of non-self S-RNases (Zhao et al. 2022; Xue 2025). Thus, the co-enrichment of transcripts of F-box/SLF-related genes and SCF-complex components in *S. tuberosa*, together with the identification of a genomic region containing S-RNase and multiple F-box genes, is consistent with the molecular architecture expected for an S-locus-mediated GSI system.

### Cluster 12 provides a transcriptional context for GSI-associated genes

The 14 transcriptional clusters indicate substantial heterogeneity among *S. tuberosa* pollen nuclei. The top marker genes describe functional differences among some of them, but they did not allow the clusters to be ordered, and trajectory inference did not establish a developmental sequence (Supplementary Fig. 3). Because the sample may contain grains at different stages and ambient RNA correction merged five pairs of clusters, the finer distinctions among clusters are not robust. Cluster 12 is best regarded as a discrete transcriptional cluster that, in the candidate-gene analysis, concentrated the expression of F-box/SLF-related genes, SKP1, CUL1, and RBX1, and it provides the context for interpreting the SI-associated genes.

### A putative multi-SLF S-locus provides genomic support

The genomic organization identified in *S. tuberosa* provides an additional line of evidence supporting the proposed GSI system. The candidate region contains an S-RNase gene associated with multiple F-box/SLF-related genes, including SLF9 and SLF8, distributed on both sides of the S-RNase within a 500-kb region of chromosome 3 (Fig. 3). The physical association of pistil-expressed S-RNase with pollen-expressed F-box/SLF genes is a characteristic feature of S-RNase-based GSI systems, and multiple SLF paralogs have been identified within S-locus regions in several species (Ushijima et al. 2003; Sassa et al. 2007; Wu et al. 2020; Xue 2025).

The organization observed in *S. tuberosa* is therefore consistent with the genomic architecture reported for multi-SLF S-loci, in which a pistil-expressed S-RNase is physically linked to a cluster of pollen-expressed F-box genes (Sassa et al. 2007; Wu et al. 2020; Hu et al. 2025). In recent comparative genomic analyses, S-haplotypes have similarly been reconstructed by identifying S-RNase and associated S-locus regions, followed by annotation of multiple SLF genes within the corresponding genomic interval (Hu et al. 2025).

The combination of genomic organization and pollen-nucleus expression provides complementary evidence for a putative S-locus in *S. tuberosa*. The RNase T2 phylogeny is consistent with this assignment: the candidate lies in the major clade that includes known S-RNases, and its divergence from the haplotype 2 copy (87.9% amino acid identity, versus 96.0–99.3% for other RNase T2 gene pairs) is the kind expected of S-alleles, but neither observation is diagnostic of S-RNase function. In the orange subfamily (Rutaceae, also Sapindales), S-RNases form an independent branch within the class III clade of T2 RNases that includes the S-RNases of Rosaceae, Solanaceae, and Plantaginaceae (Hu et al. 2025), which resembles the position of the *S. tuberosa* candidate in our tree; however, we did not include the *Citrus* S-RNases explicitly, so this comparison is qualitative. Whereas the genomic data reveal an S-RNase region containing multiple F-box/SLF-related genes, the transcriptomic data show co-enrichment of SLF9, SKP1, CUL1, and RBX1 in cluster 12. Together, these findings support the hypothesis that this region is associated with the SI machinery in *S. tuberosa*, although functional validation of allele-specific recognition and S-RNase degradation will be required to establish its role directly.

### A proposed mechanism for S-RNase-mediated pollen rejection

Based on these findings, we propose a model in which pollen-expressed SLF/F-box proteins interact with the SCF ubiquitin-ligase machinery to determine the fate of S-RNase within the pollen tube (Fig. 4). In compatible interactions, recognition of non-self S-RNase by SLF-containing SCF complexes promotes its ubiquitination and subsequent degradation through the 26S proteasome, allowing pollen-tube growth to continue (Qiao et al. 2004; Sijacic et al. 2004; Kubo et al. 2010; Sun et al. 2018; Xue 2025). In incompatible interactions, self S-RNase escapes productive recognition and degradation, retaining its ribonuclease activity and ultimately inhibiting pollen-tube growth (McClure et al. 1989; Goldraij et al. 2006; Xue 2025). This mechanism is consistent with the established role of S-RNase as the pistil determinant of S-RNase-based GSI and with the involvement of pollen-expressed F-box proteins in non-self recognition (Kao and Tsukamoto 2004; Fujii et al. 2016; Xue 2025). Because SKP1, CUL1, and RBX1 are shared by many SCF complexes, their enrichment is necessary but not specific for SCF(SLF), and the model relies on the F-box/SLF genes and the S-locus organization.

**Figure 4.**
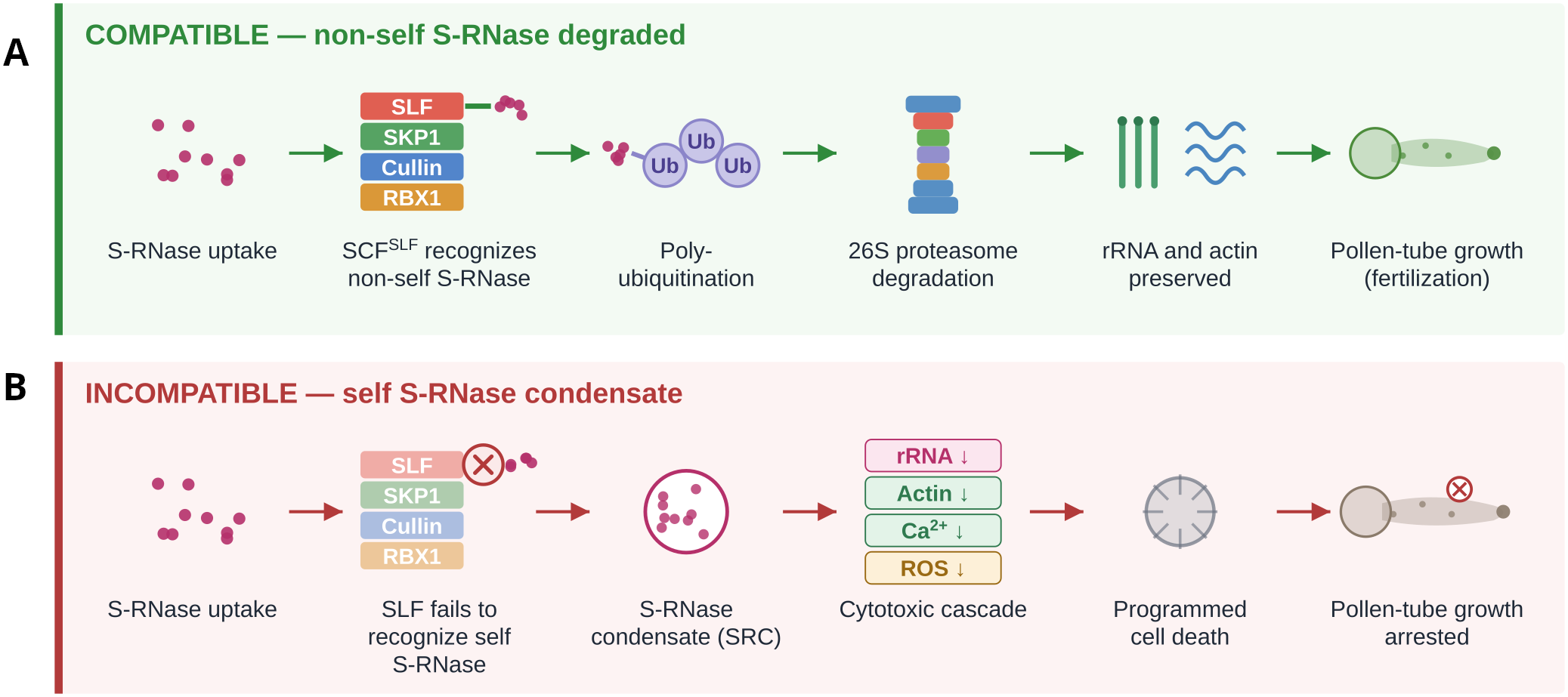
Model of S-RNase-based gametophytic self-incompatibility in *Spondias tuberosa* pollen tubes. (A) Compatible pollination: S-RNase from the stylar extracellular matrix is taken up non-selectively by pollen tubes; SCF(SLF) recognizes non-self S-RNase, which is polyubiquitinated and degraded by the 26S proteasome, preserving rRNA and the actin cytoskeleton and allowing tube growth. (B) Incompatible pollination: SLF fails to recognize self S-RNase, which forms a condensate (SRC), triggering rRNA degradation, actin disruption, Ca²⁺ depletion, ROS suppression and programmed cell death. The events in (A) and (B) are based on studies in other species (e.g., Xue 2025) and were not tested here. This explanatory diagram was drawn with AI assistance (see the declaration on generative AI).

However, the proposed mechanism should be regarded as a working model rather than a direct functional demonstration. The present study provides transcriptomic and genomic evidence for candidate components of the system, but functional assays demonstrating allele-specific recognition between SLF proteins and S-RNases, ubiquitination, or S-RNase degradation were not performed. Pollen was collected from flowers without controlled pollination, so the sample may contain grains at different stages, the self or non-self status of the pollen is unknown, and the pollen-tube and pistil-interaction events depicted in the model (Fig. 4) are not assigned to any cluster and are inferred from studies in other species. In addition, mature pollen stores many transcripts that are required for later tube growth (Honys and Twell 2004), so transcript signatures in mature pollen do not necessarily mark stages of the pollen–pistil interaction.

Cluster 12 comprised only 180 nuclei and showed a higher fraction of predicted doublets (24.4%) and a higher median UMI count (5,494) than the other clusters; although its signature persisted after removal of predicted doublets, after adjustment for sequencing depth, and after ambient RNA correction, the reason for its high RNA content was not investigated, and CUL1 and RBX1 are broadly expressed genes. No developmental order of the clusters was established (the maximal Monocle3 pseudotime of cluster 12, a discrete island in the UMAP, is expected by construction, the order of the other clusters was not robustly recovered, and Monocle3 was run on the UMAP embedding, which does not preserve distances); the candidate genes were chosen a priori and were not among the top-100 markers of any cluster, so their enrichment in cluster 12 was tested separately, the expression of the S-RNase in the style was not examined, and the snRNA-seq reads were analyzed against one haplotype of the assembly, so S-haplotype-specific polymorphism was not assessed.

The SLF8 and SLF9 designations reflect best-hit annotation rather than orthology to specific SLF lineages. Of the ten F-box-related genes in the region, only SLF9 and one additional F-box gene (hap1_scaffold_3_000790) were evaluated in the snRNA-seq data (Fig. 2); the expression of the remaining S-locus-linked F-box genes, seven of which are StringTie models, remains to be assessed. The number of ten is probably an overestimate of SLF-type genes: STRG.7484 spans only 225 bp, STRG.7487 is an F-box/kelch-repeat protein, and domain composition (F-box plus FBA) and completeness of the open reading frames were not verified.

Because pollen came from a single plant, each haploid grain carries one of two S-haplotypes, and reads were mapped to haplotype 1 only; transcripts of SLF alleles of the other haplotype may map poorly, which could reduce SLF detection (SLF9 was detected in 37.2% of cluster 12 nuclei) and was not tested. Finally, the downstream events depicted in Fig. 4 (rRNA degradation, actin disruption, Ca²⁺ and ROS changes, and programmed cell death) are drawn from studies in other species and were not tested here.

Quality control used a fixed upper limit of 2,500 detected genes, which truncates the distribution of detected genes in several clusters (Supplementary Fig. 2A). Further limitations are that the median ambient RNA estimated by decontX was high in several clusters (up to 72%), and re-clustering of decontX-corrected counts merged five pairs of clusters (1 and 3, 2 and 11, 5 and 10, 6 and 9, and 7 and 13), so these finer distinctions are not robust; SKP1, CUL1 and RBX1 are shared by many SCF complexes, so their enrichment is necessary but not specific for SCF(SLF); the S-RNase identity rests on annotation and on a phylogeny with low support at deep nodes, in which the candidate is not nested within the known S-RNase groups, the *Citrus* references are annotated only as RNase T2 so that no Rutaceae S-RNase was identified as such, and the haplotype 2 counterpart was identified by phylogenetic pairing and conserved gene structure, without comparing the gene content flanking the S-locus between haplotypes; and several F-box models are fragmentary StringTie models. In addition, the lipid- and cuticle-rich cluster 11 may represent anther-wall cells rather than pollen nuclei; whether *S. tuberosa* pollen is bicellular or tricellular at anthesis was not determined, so the gamete-associated cluster 4 (RWP-RK and GAMETE EXPRESSED genes) may represent generative-cell or sperm-cell nuclei; the annotation of the top-marker lists is limited (29– 58% of the genes per cluster have a GO term); and cluster 12 may be a distinct type of nucleus (for example, intact vegetative nuclei) rather than a developmental state.

Taken together, our results extend the phenotypic evidence for self-incompatibility in *S. tuberosa* by identifying a candidate molecular architecture consistent with S-RNase-mediated gametophytic self-incompatibility. The combination of a putative S-locus containing S-RNase and multiple F-box/SLF-related genes with enriched expression of SLF/F-box and SCF-complex components in pollen is consistent with a GSI system. These findings offer a molecular framework for understanding pollen compatibility in *S. tuberosa* and provide a basis for future functional studies aimed at resolving S-haplotype specificity and experimentally validating the proposed pollen–pistil recognition mechanism.

### Implications for genetic improvement

If the putative GSI system is confirmed, it would have practical consequences for umbu breeding and propagation. Where trees are propagated clonally, plantings of a single clone, or of clones sharing S-alleles, would be cross-incompatible, so S-genotyping could guide the choice of pollinizers. Whether self-incompatibility also shapes cross-compatibility among *Spondias* species, including the interspecific hybrids documented in the genus, will require controlled crosses, S-haplotype genotyping, and functional validation of candidate SLF/S-RNase interactions.

## Accession numbers

Genome and single-nucleus RNA-seq data from this article can be found under BioProject PRJNA935689 (single-nucleus RNA-seq: SRA runs SRR40468411 and SRR40468410).

## CRediT authorship contribution statement

Dayane Kelly da Silva: Conceptualization, Investigation, Writing – original draft. André Marques: Conceptualization, Investigation, Writing – original draft. Cícero Almeida: Conceptualization, Investigation, Writing – original draft.

## Acknowledgements and funding

We thank the Federal University of Alagoas for the laboratories and scientific support and the Conselho Nacional de Desenvolvimento Científico e Tecnológico (CNPq) [research productivity fellowship to C.A., grant number 311447/2023-6]. The funder had no role in the study design, data collection and analysis, interpretation of the results, or writing of the manuscript.

## Declaration of generative AI and AI-assisted technologies in the writing process

During the preparation of this work the authors used Claude (Anthropic) to draft and revise parts of the text, to prepare figures from the authors’ own data, and to write analysis scripts. After using this tool, the authors reviewed and edited the content as needed and take full responsibility for the content of the publication.

## Data availability

Raw single-nucleus RNA-seq reads are available at the NCBI Sequence Read Archive (BioProject PRJNA935689; runs SRR40468411 and SRR40468410). The marker, enrichment, S-locus, and quality-control tables are provided as Supplementary Tables 1–5, the RNase T2 alignment and tree as Supplementary Data 1, and the analysis scripts as Supplementary Data 2. The Cell Ranger expression matrices and the Seurat object are available from the corresponding author upon reasonable request.

---

**Supplementary Figure 1** Complete map and gene list of the putative S-locus region on chromosome 3. The upper part shows the genomic map as in Fig. 3. The table lists all 33 gene models in the 17.76–18.26 Mb window with gene ID (the prefix hap1_scaffold_3_ is omitted), gene model (arrow, direction of transcription), functional annotation, strand, coordinates (bp), and distance to the previous gene (overlap when negative). Shading highlights the S-RNase (red) and the SLF genes (green). The figure was prepared with AI assistance from the authors’ data (see the declaration on generative AI).

**Supplementary Figure 2** Quality-control diagnostics for cluster 12. (A) Number of UMIs, number of detected genes, scDblFinder doublet score, and decontX ambient RNA contamination in each cluster. (B) Module scores of the top 25 marker genes of clusters 1 and 11 (score_cl1_1 and score_cl11_1) and cluster 4 (score_cl4_1) in each cluster. (C) UMAP after removal of predicted doublets and re-clustering, colored by the new clusters (left) and by the original cluster (right); the new cluster 11 corresponds to original cluster 12. The figure was prepared with AI assistance from the authors’ data (see the declaration on generative AI).

**Supplementary Figure 3** Exploratory trajectory inference of the 14 clusters. (A) Monocle3 trajectory on the UMAP, colored by pseudotime (root at cluster 0); cluster 12 forms a separate island connected to the remaining nuclei by a single long branch. (B) Monocle3 pseudotime per cluster, with clusters ordered by median pseudotime. The analysis is exploratory and does not establish a developmental order of the clusters.

**Supplementary Figure 4** Maximum-likelihood phylogeny of RNase T2 proteins. The tree includes 17 RNase T2 proteins of *S. tuberosa* (haplotype 1, dark blue; haplotype 2, light blue; the S-RNase candidate hap1_scaffold_3_000583, red) and 90 reference sequences (S-RNases and S-like RNases of Pyrus, Nicotiana, Petunia, Solanum, and Antirrhinum, orange; Citrus, green; other Sapindales, purple; other references, gray), rooted on fungal RNase T2 proteins (black). Circles on nodes indicate ultrafast bootstrap support (filled, ≥ 95%; open, 70–94%); the deep nodes have low support. Gene identifiers are abbreviated (scN_xxxxxx = scaffold N, gene xxxxxx). Four haplotype 2 genes on scaffold 2 that were identical to their haplotype 1 counterparts were removed as duplicates before the analysis. WAG+R4 model; 183 aligned sites. Reference labels are the UniProt names of proteins that carry the RNase T2 domain (PF00445); some predicted proteins carry non-RNase names from automated annotation. The tree was drawn with a script written with AI assistance (see the declaration on generative AI)

**Supplementary Table 1** Top marker genes of each cluster (up to 100 per cluster, ranked by average log2 fold change; 1,244 genes in total) with their Blast2GO annotation (BLASTx description, Gene Ontology terms, and InterPro identifiers). Gene IDs are given as in the Seurat object (hyphens) and as in the genome annotation (underscores).

**Supplementary Table 2** Gene Ontology (GO) terms enriched among the top marker genes of each cluster (one-sided Fisher’s exact test of each cluster list against the pooled lists of the other clusters; terms present in at least three genes of the cluster; Benjamini–Hochberg FDR over 117 tests), and the number of genes per cluster with Blast2GO annotation and with at least one GO term.

**Supplementary Table 3** Gene models in the putative S-locus region (chromosome 3 = scaffold 3; 17,760,000–18,260,000 bp). Columns: gene number (as in Fig. 3), gene ID, annotation source (Helixer or StringTie), start, end, strand, functional annotation, distance to the previous gene (bp; negative values indicate overlap), and color class. Gene IDs here use underscores (hap1_scaffold_3_), whereas the Seurat-derived IDs in Fig. 2 and Supplementary Table 1 use hyphens (hap1-scaffold-3-).

**Supplementary Table 4** Quality control and robustness of cluster 12. (A) Number of nuclei, median UMIs and genes, percentage of predicted doublets (scDblFinder), mean doublet score, and median ambient RNA contamination (decontX) per cluster. (B) Percentage of nuclei with the candidate genes detected in predicted singlets and doublets of cluster 12 and in the other clusters, with Fisher’s exact test P values (cluster 12 singlets versus singlets of other clusters). (C) Summary of the re-clustering after removal of predicted doublets. (D) Cross-tabulation of original and new clusters.

**Supplementary Table 5** Robustness of cluster 12 and of the clusters. (A) Detection of the candidate genes in cluster 12 and in nuclei of other clusters with UMI counts within the 10th–90th percentile range of cluster 12 (n = 6,470), with adjusted odds ratios and P values from logistic regression including log(nUMI), and Fisher’s exact test P values for the depth-matched comparison. (B) Cross-tabulation of the original clusters and the clusters obtained after re-clustering decontX-corrected counts (adjusted Rand index = 0.66), with the best-matching new cluster, recall, and precision for each original cluster.

## References

Almeida, A.L.S., Albuquerque, U.P. & Castro, C.C. (2011). Reproductive biology of *Spondias tuberosa* Arruda (Anacardiaceae), an endemic fructiferous species of the caatinga (dry forest), under different management conditions in northeastern Brazil. Journal of Arid Environments, 75, 330–337. 10.1016/j.jaridenv.2010.11.003

Balbino, E., Caetano, B. & Almeida, C. (2018). Phylogeographic structure of *Spondias tuberosa* (Anacardiaceae): seasonally dry tropical forest as a large and continuous refuge. Tree Genetics & Genomes, 14, 1–10. 10.1007/s11295-018-1279-4

Blum, M., Chang, H.-Y., Chuguransky, S., Grego, T., Kandasaamy, S., Mitchell, A., Nuka, G., Paysan-Lafosse, T., Qureshi, M., Raj, S., et al. (2021). The InterPro protein families and domains database: 20 years on. Nucleic Acids Research, 49, D344–D354. 10.1093/nar/gkaa977

Campoy, J.A., Sun, H., Goel, M., Jiao, W.-B., Folz-Donahue, K., Wang, N., Rubio, M., Liu, C., Kukat, C., Ruiz, D., Huettel, B. & Schneeberger, K. (2020). Gamete binning: chromosome-level and haplotype-resolved genome assembly enabled by high-throughput single-cell sequencing of gamete genomes. Genome Biology, 21, 306. 10.1186/s13059-020-02235-5

Cao, J., Spielmann, M., Qiu, X., Huang, X., Ibrahim, D.M., Hill, A.J., Zhang, F., Mundlos, S., Christiansen, L., Steemers, F.J., Trapnell, C. & Shendure, J. (2019). The single-cell transcriptional landscape of mammalian organogenesis. Nature, 566, 496–502. 10.1038/s41586-019-0969-x

Capella-Gutiérrez, S., Silla-Martínez, J.M. & Gabaldón, T. (2009). trimAl: a tool for automated alignment trimming in large-scale phylogenetic analyses. Bioinformatics, 25, 1972–1973. 10.1093/bioinformatics/btp348

Conesa, A., Götz, S., García-Gómez, J.M., Terol, J., Talón, M. & Robles, M. (2005). Blast2GO: a universal tool for annotation, visualization and analysis in functional genomics research. Bioinformatics, 21, 3674–3676. 10.1093/bioinformatics/bti610

Coulibaly, D., Gao, F., Bai, Y., Ouma, K.O., Antwi-Boasiako, A., Zhou, P., et al. (2024). Molecular Research Progress on Gametophytic Self-Incompatibility in Rosaceae Species. Horticulturae, 10, 1101.

Eddy, S.R. (2011). Accelerated profile HMM searches. PLoS Computational Biology, 7, e1002195. 10.1371/journal.pcbi.1002195

Fujii, S., Kubo, K.-I. & Takayama, S. (2016). Non-self- and self-recognition models in plant self-incompatibility. Nature Plants, 2, 16130. 10.1038/nplants.2016.130

Germain, P.-L., Lun, A., Garcia Meixide, C., Macnair, W. & Robinson, M.D. (2022). Doublet identification in single-cell sequencing data using scDblFinder. F1000Research, 10, 979. 10.12688/f1000research.73600.2

Goldraij, A., Kondo, K., Lee, C.B., Hancock, C.N., Sivaguru, M., Vazquez-Santana, S., Kim, S., Phillips, T.E., Cruz-Garcia, F. & McClure, B. (2006). Compartmentalization of S-RNase and HT-B degradation in self-incompatible *Nicotiana*. Nature, 439, 805–810. 10.1038/nature04491

Guindon, S., Dufayard, J.-F., Lefort, V., Anisimova, M., Hordijk, W. & Gascuel, O. (2010). New algorithms and methods to estimate maximum-likelihood phylogenies: assessing the performance of PhyML 3.0. Systematic Biology, 59, 307–321. 10.1093/sysbio/syq010

Hao, Y., Stuart, T., Kowalski, M.H., Choudhary, S., Hoffman, P., Hartman, A., Srivastava, A., Molla, G., Madad, S., Fernandez-Granda, C. & Satija, R. (2024). Dictionary learning for integrative, multimodal and scalable single-cell analysis. Nature Biotechnology, 42, 293–304. 10.1038/s41587-023-01767-y

Hoang, D.T., Chernomor, O., von Haeseler, A., Minh, B.Q. & Vinh, L.S. (2018). UFBoot2: improving the ultrafast bootstrap approximation. Molecular Biology and Evolution, 35, 518–522. 10.1093/molbev/msx281

Holst, F., Bolger, A., Günther, C., Maß, J., Triesch, S., Kindel, F., et al. (2023). Helixer – de novo prediction of primary eukaryotic gene models combining deep learning and a hidden Markov model. bioRxiv (preprint). 10.1101/2023.02.06.527280

Honys, D. & Twell, D. (2004). Transcriptome analysis of haploid male gametophyte development in *Arabidopsis*. Genome Biology, 5, R85. 10.1186/gb-2004-5-11-r85

Hu, J., Du, Z., Liu, C., et al. (2025). Pan-S-locus analysis reveals insights into the origin and evolution of self-incompatibility in the orange subfamily. Genome Biology, 26, 344. 10.1186/s13059-025-03817-x

Igic, B. & Kohn, J.R. (2001). Evolutionary relationships among self-incompatibility RNases. Proceedings of the National Academy of Sciences of the USA, 98, 13167–13171. 10.1073/pnas.231386798

Jones, P., Binns, D., Chang, H.-Y., Fraser, M., Li, W., McAnulla, C., McWilliam, H., Maslen, J., Mitchell, A., Nuka, G., Pesseat, S., Quinn, A.F., Sangrador-Vegas, A., Scheremetjew, M., Yong, S.-Y., Lopez, R. & Hunter, S. (2014). InterProScan 5: genome-scale protein function classification. Bioinformatics, 30, 1236–1240. 10.1093/bioinformatics/btu031

Kalyaanamoorthy, S., Minh, B.Q., Wong, T.K.F., von Haeseler, A. & Jermiin, L.S. (2017). ModelFinder: fast model selection for accurate phylogenetic estimates. Nature Methods, 14, 587–589. 10.1038/nmeth.4285

Kao, T.-H. & Tsukamoto, T. (2004). The molecular and genetic bases of S-RNase-based self-incompatibility. The Plant Cell, 16(Suppl.), S72–S83. 10.1105/tpc.016154

Katoh, K. & Standley, D.M. (2013). MAFFT multiple sequence alignment software version 7: improvements in performance and usability. Molecular Biology and Evolution, 30, 772–780. 10.1093/molbev/mst010

Kearse, M., Moir, R., Wilson, A., Stones-Havas, S., Cheung, M., Sturrock, S., Buxton, S., Cooper, A., Markowitz, S., Duran, C., Thierer, T., Ashton, B., Meintjes, P. & Drummond, A. (2012). Geneious Basic: an integrated and extendable desktop software platform for the organization and analysis of sequence data. Bioinformatics, 28, 1647–1649. 10.1093/bioinformatics/bts199

Kubo, K., Entani, T., Takara, A., Wang, N., Fields, A.M., Hua, Z., Toyoda, M., Kawashima, S., Ando, T., Isogai, A., Kao, T.-H. & Takayama, S. (2010). Collaborative non-self recognition system in S-RNase-based self-incompatibility. Science, 330, 796–799. 10.1126/science.1195243.

Leite, A.V.L. (2006). Sistema reprodutivo em plantas da Caatinga: evidências de um padrão. PhD thesis, Universidade Federal de Pernambuco, Recife, Brazil

Liang, M., Cao, Z., Zhu, A., Liu, Y., Tao, M., Yang, H., Xu, Q., Wang, S., Liu, J., Li, Y., Chen, C., Xie, Z., Deng, C., Ye, J., Guo, W., Xu, Q., Xia, R., Larkin, R.M., Deng, X., Bosch, M., Franklin-Tong, V.E. & Chai, L. (2020). Evolution of self-compatibility by a mutant Sm-RNase in citrus. Nature Plants, 6, 131–142. 10.1038/s41477-020-0597-3

Loureiro, J., Rodriguez, E., Doležel, J. & Santos, C. (2007). Two new nuclear isolation buffers for plant DNA flow cytometry: a test with 37 species. Annals of Botany, 100, 875–888. 10.1093/aob/mcm152

Manni, M., Berkeley, M.R., Seppey, M., Simão, F.A. & Zdobnov, E.M. (2021). BUSCO update: novel and streamlined workflows along with broader and deeper phylogenetic coverage for scoring of eukaryotic, prokaryotic, and viral genomes. Molecular Biology and Evolution, 38, 4647–4654. 10.1093/molbev/msab199

McClure, B.A., Gray, J.E., Anderson, M.A. & Clarke, A.E. (1989). Style self-incompatibility gene products of *Nicotiana alata* are ribonucleases. Nature, 342, 955–957. 10.1038/342955a0

Minh, B.Q., Schmidt, H.A., Chernomor, O., Schrempf, D., Woodhams, M.D., von Haeseler, A. & Lanfear, R. (2020). IQ-TREE 2: new models and efficient methods for phylogenetic inference in the genomic era. Molecular Biology and Evolution, 37, 1530–1534. 10.1093/molbev/msaa015

Mistry, J., Chuguransky, S., Williams, L., Qureshi, M., Salazar, G.A., Sonnhammer, E.L.L., Tosatto, S.C.E., Paladin, L., Raj, S., Richardson, L.J., Finn, R.D. & Bateman, A. (2021). Pfam: the protein families database in 2021. Nucleic Acids Research, 49, D412–D419. 10.1093/nar/gkaa913

Nadia, T.L., Machado, I.C. & Lopes, A.V. (2007). Polinização de Spondias tuberosa Arruda (Anacardiaceae) e análise da partilha de polinizadores com Ziziphus joazeiro Mart. (Rhamnaceae), espécies frutíferas e endêmicas da Caatinga. Revista Brasileira de Botânica, 30, 89–100

Pertea, M., Pertea, G.M., Antonescu, C.M., Chang, T.-C., Mendell, J.T. & Salzberg, S.L. (2015). StringTie enables improved reconstruction of a transcriptome from RNA-seq reads. Nature Biotechnology, 33, 290–295. 10.1038/nbt.3122

Qiao, H., Wang, H., Zhao, L., Zhou, J., Lai, Z., Zhang, Y., Robbins, T.P. & Xue, Y. (2004). The F-box protein AhSLF-S2 controls the pollen function of S-RNase-based self-incompatibility. The Plant Cell, 16, 2307–2322. 10.1105/tpc.104.024919

Sassa, H., Kakui, H., Miyamoto, M., Suzuki, Y., Hanada, T., Ushijima, K., Kusaba, M., Hirano, H. & Koba, T. (2007). S locus F-box brothers: multiple and pollen-specific F-box genes with S haplotype-specific polymorphisms in apple and Japanese pear. Genetics, 175, 1869–1881. 10.1534/genetics.106.068858.

Satija, R., Farrell, J.A., Gennert, D., Schier, A.F. & Regev, A. (2015). Spatial reconstruction of single-cell gene expression data. Nature Biotechnology, 33, 495–502. 10.1038/nbt.3192

Sijacic, P., Wang, X., Skirpan, A.L., Wang, Y., Dowd, P.E., McCubbin, A.G., Huang, S. & Kao, T.-H. (2004). Identification of the pollen determinant of S-RNase-mediated self-incompatibility. Nature, 429, 302–305. 10.1038/nature02523

Stuart, T., Butler, A., Hoffman, P., Hafemeister, C., Papalexi, E., Mauck III, W.M., Hao, Y., Stoeckius, M., Smibert, P. & Satija, R. (2019). Comprehensive integration of single-cell data. Cell, 177, 1888–1902.e21. 10.1016/j.cell.2019.05.031

Sun, L., Williams, J.S., Li, S., Wu, L., Khatri, W.A., Stone, P.G., Keebaugh, M.D. & Kao, T.-H. (2018). S-locus F-box proteins are solely responsible for S-RNase-based self-incompatibility of *Petunia* pollen. The Plant Cell, 30, 2959–2972. 10.1105/tpc.18.00615

The UniProt Consortium (2025). UniProt: the Universal Protein Knowledgebase in 2025. Nucleic Acids Research, 53, D609–D617. 10.1093/nar/gkae1010

Ushijima, K., Sassa, H., Dandekar, A.M., Gradziel, T.M., Tao, R. & Hirano, H. (2003). Structural and transcriptional analysis of the self-incompatibility locus of almond: identification of a pollen-expressed F-box gene with haplotype-specific polymorphism. The Plant Cell, 15, 771– 781. 10.1105/tpc.009290.

Wu, L., Williams, J.S., Sun, L. & Kao, T.-H. (2020). Sequence analysis of the *Petunia inflata* S-locus region containing 17 S-locus F-box genes and the S-RNase gene involved in self-incompatibility. The Plant Journal, 104, 1348–1368. 10.1111/tpj.15005.

Xue, Y. (2025). S-RNase-based self-incompatibility in angiosperms: degradation, condensation, and evolution. Plant Physiology, 199, kiaf360. 10.1093/plphys/kiaf360

Yang, S., Corbett, S.E., Koga, Y., Wang, Z., Johnson, W.E., Yajima, M. & Campbell, J.D. (2020). Decontamination of ambient RNA in single-cell RNA-seq with DecontX. Genome Biology, 21, 57. 10.1186/s13059-020-1950-6

Zhang, D., Li, Y.-Y., Zhao, X., Zhang, C., Liu, D.-K., Lan, S., Yin, W. & Liu, Z.-J. (2024). Molecular insights into self-incompatibility systems: from evolution to breeding. Plant Communications, 5, 100719. 10.1016/j.xplc.2023.100719

Zhao, H., Zhang, Y., Zhang, H., Song, Y., Zhao, F., Zhang, Y., Zhu, S., Zhang, H., Zhou, Z., Guo, H., Li, M., Li, J., Gao, Q., Han, Q., Huang, H., Copsey, L., Li, Q., Chen, H., Coen, E., Zhang, Y. & Xue, Y. (2022). Origin, loss, and regain of self-incompatibility in angiosperms. The Plant Cell, 34, 579–596. 10.1093/plcell/koab266.

Zheng, G.X.Y., Terry, J.M., Belgrader, P., Ryvkin, P., Bent, Z.W., Wilson, R., Ziraldo, S.B., Wheeler, T.D., McDermott, G.P., Zhu, J., Gregory, M.T., Shuga, J., Montesclaros, L., Underwood, J.G., Masquelier, D.A., Nishimura, S.Y., Schnall-Levin, M., Wyatt, P.W., Hindson, C.M., Bharadwaj, R., Wong, A., Ness, K.D., Beppu, L.W., Deeg, H.J., McFarland, C., Loeb, K.R., Valente, W.J., Ericson, N.G., Stevens, E.A., Radich, J.P., Mikkelsen, T.S., Hindson, B.J. & Bielas, J.H. (2017). Massively parallel digital transcriptional profiling of single cells. Nature Communications, 8, 14049. 10.1038/ncomms14049

