## Supplementary tables for "Transcriptomic and genomic evidence is consistent with a putative S-RNase-based gametophytic self-incompatibility system in *Spondias tuberosa*": Figure_Suplementar_1.pdf

### Genomic organization and functional annotation of the putative S-locus in *Spondias tuberosa*

**Chromosome 3 (scaffold 3): 17,760,000 - 18,260,000 bp (window size: 500 kb)**

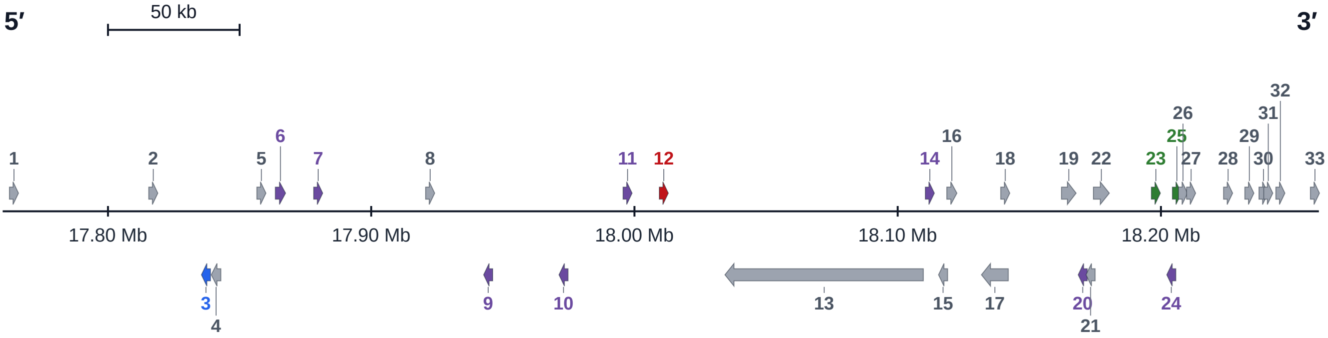



| # | Gene ID | Model | Annotation | Strand | Coordinates (bp) | Distance to previous gene |
|---|---|---|---|---|---|---|
| **1** | **000582** | → | Monofunctional biosynthetic peptidoglycan transglycosylase | + | 17,763,802–17,764,748 | |
| **2** | **STRG.7475** | → | auxin-responsive protein SAUR50 | + | 17,816,880–17,817,539 | 52,132 |
| **3** | **000792** | ← | transcription initiation factor TFIID subunit 14b-like isoform X1 | − | 17,835,529–17,838,917 | 17,990 |
| **4** | **000791** | ← | uncharacterized protein LOC8267106 isoform X1 | − | 17,839,232–17,842,866 | 315 |
| **5** | **STRG.7478** | → | uncharacterized protein LOC132281054 | + | 17,858,115–17,858,457 | 15,249 |
| **6** | **STRG.7479** | → | S-locus F-box protein | + | 17,863,577–17,867,464 | 5,120 |
| **7** | **STRG.7480** | → | putative F-box protein | + | 17,879,470–17,880,263 | 12,006 |
| **8** | **STRG.7481** | → | No annotation | + | 17,922,237–17,922,540 | 41,974 |
| **9** | **000790** | ← | S-locus F-box protein | − | 17,943,625–17,945,239 | 21,085 |
| **10** | **STRG.7483** | ← | S-locus F-box protein | − | 17,971,889–17,974,204 | 26,650 |
| **11** | **STRG.7484** | → | S-locus F-box protein | + | 17,997,266–17,997,490 | 23,062 |
| **12** | **000583** | → | **S24-RNase** | + | 18,010,611–18,011,700 | 13,121 |
| **13** | **STRG.7486** | ← | hypothetical protein ACOSQ3_022811 | − | 18,034,364–18,109,748 | 22,664 |
| **14** | **STRG.7487** | → | F-box/kelch-repeat protein | + | 18,110,903–18,113,541 | 1,155 |
| **15** | **STRG.7488** | ← | No annotation | − | 18,116,219–18,118,243 | 2,678 |
| **16** | **STRG.7489** | → | hypothetical protein Pint_01671 | + | 18,118,643–18,122,488 | 400 |
| **17** | **STRG.7490** | ← | uncharacterized protein LOC100854961 | − | 18,131,814–18,142,016 | 9,326 |
| **18** | **STRG.7491** | → | hypothetical protein TETHAR_037409 | + | 18,140,760–18,140,975 | overlap 1,256 |
| **19** | **000584** | → | calcium-dependent protein kinase 28-like | + | 18,162,219–18,167,793 | 20,203 |
| **20** | **STRG.7493** | ← | F-box protein | − | 18,169,555–18,171,031 | 1,762 |
| **21** | **000789** | ← | hypothetical protein Q3G72_019823 | − | 18,171,883–18,174,659 | 852 |
| **22** | **000585** | → | DNA-(apurinic or apyrimidinic site) lyase 2-like isoform X1 | + | 18,174,342–18,180,393 | overlap 317 |
| **23** | **000586** | → | **SLF9 protein** | + | 18,197,231–18,198,930 | 16,838 |
| **24** | **STRG.7498** | ← | F-box protein | − | 18,203,180–18,204,673 | 4,250 |
| **25** | **000587** | → | **SLF8 protein** | + | 18,205,858–18,206,264 | 1,185 |
| **26** | **000588** | → | No annotation | + | 18,208,269–18,208,503 | 2,005 |
| **27** | **000589** | → | chaperone protein dnaJ 11, chloroplastic-like | + | 18,211,030–18,211,910 | 2,527 |
| **28** | **000590** | → | armadillo repeat only 2 | + | 18,224,167–18,226,858 | 12,257 |
| **29** | **000591** | → | ferredoxin--NADP reductase, leaf-type isozyme, chloroplastic | + | 18,232,252–18,234,949 | 5,394 |
| **30** | **STRG.7506** | → | No annotation | + | 18,238,801–18,239,105 | 3,852 |
| **31** | **000592** | → | cold shock protein 1-like | + | 18,239,820–18,241,759 | 715 |
| **32** | **000593** | → | thaumatin-like protein 1 | + | 18,244,193–18,246,547 | 2,434 |
| **33** | **000594** | → | thaumatin-like protein 1 | + | 18,257,638–18,259,388 | 11,091 |

**Gene function (color code)**

- S-RNase (RNase T2)
- SLF genes (SLF8, SLF9)
- Other F-box / S-locus F-box proteins
- Transcription initiation factor
- Other / hypothetical / no annotation

Arrows follow the transcription direction (+ strand above the axis, − strand below); numbers refer to the table.

Gene positions and sizes are drawn to scale. Gene IDs omit the prefix *hap1_scaffold_3_*.

Distance = start of the gene minus the end of the previous gene (overlap when negative).
