## Supplementary figures and images for "Transcriptomic and genomic evidence is consistent with a putative S-RNase-based gametophytic self-incompatibility system in *Spondias tuberosa*"

### Figure_Suplementar_2_QC_doublets.pdf

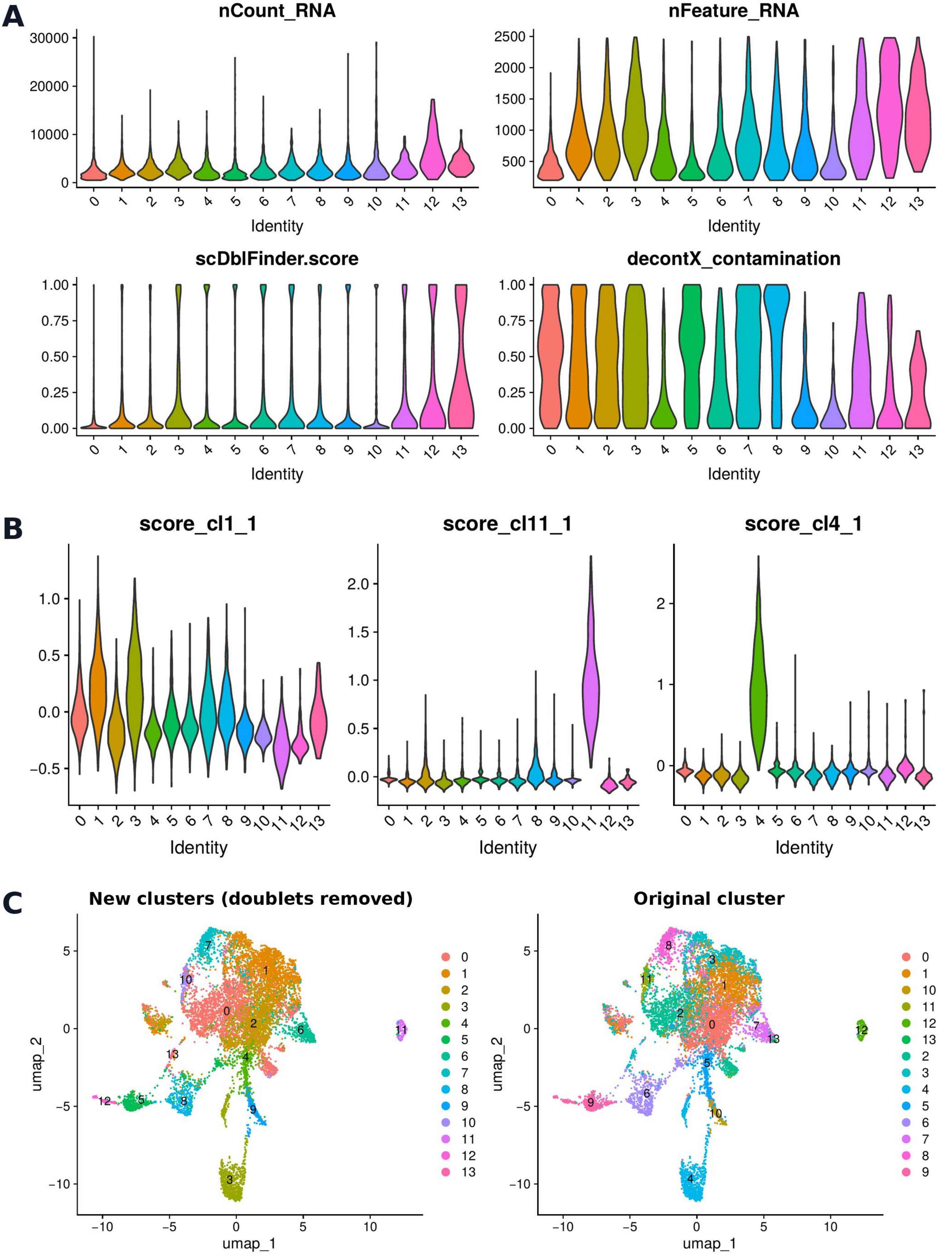

A
nCount_RNA
30000
20000
10000
0
0 1 2 3 4 5 6 7 8 9 10 11 12 13
Identity
nFeature_RNA
2500
2000
1500
1000
500
0 1 2 3 4 5 6 7 8 9 10 11 12 13
Identity
scDblFinder.score
1.00
0.75
0.50
0.25
0.00
0 1 2 3 4 5 6 7 8 9 10 11 12 13
Identity
decontX_contamination
1.00
0.75
0.50
0.25
0.00
0 1 2 3 4 5 6 7 8 9 10 11 12 13
Identity
B
score_cl1_1
1.0
0.5
0.0
−0.5
0 1 2 3 4 5 6 7 8 9 10 11 12 13
Identity
score_cl11_1
2.0
1.5
1.0
0.5
0.0
0 1 2 3 4 5 6 7 8 9 10 11 12 13
Identity
score_cl4_1
2
1
0
0 1 2 3 4 5 6 7 8 9 10 11 12 13
Identity
C
New clusters (doublets removed)
umap_2
5
0
−5
−10
7
1
10
0
2
6
11
13
4
12
5
8
9
3
−10 −5 0 5 10
umap_1
0
1
2
3
4
5
6
7
8
9
10
11
12
13
Original cluster
umap_2
5
0
−5
−10
8
3
11
1
2
0
7
13
12
5
6
9
10
4
−10 −5 0 5 10
umap_1
0
1
10
11
12
13
2
3
4
5
6
7
8
9

### Figure_Suplementar_3_Trajetoria_Spondias.pdf

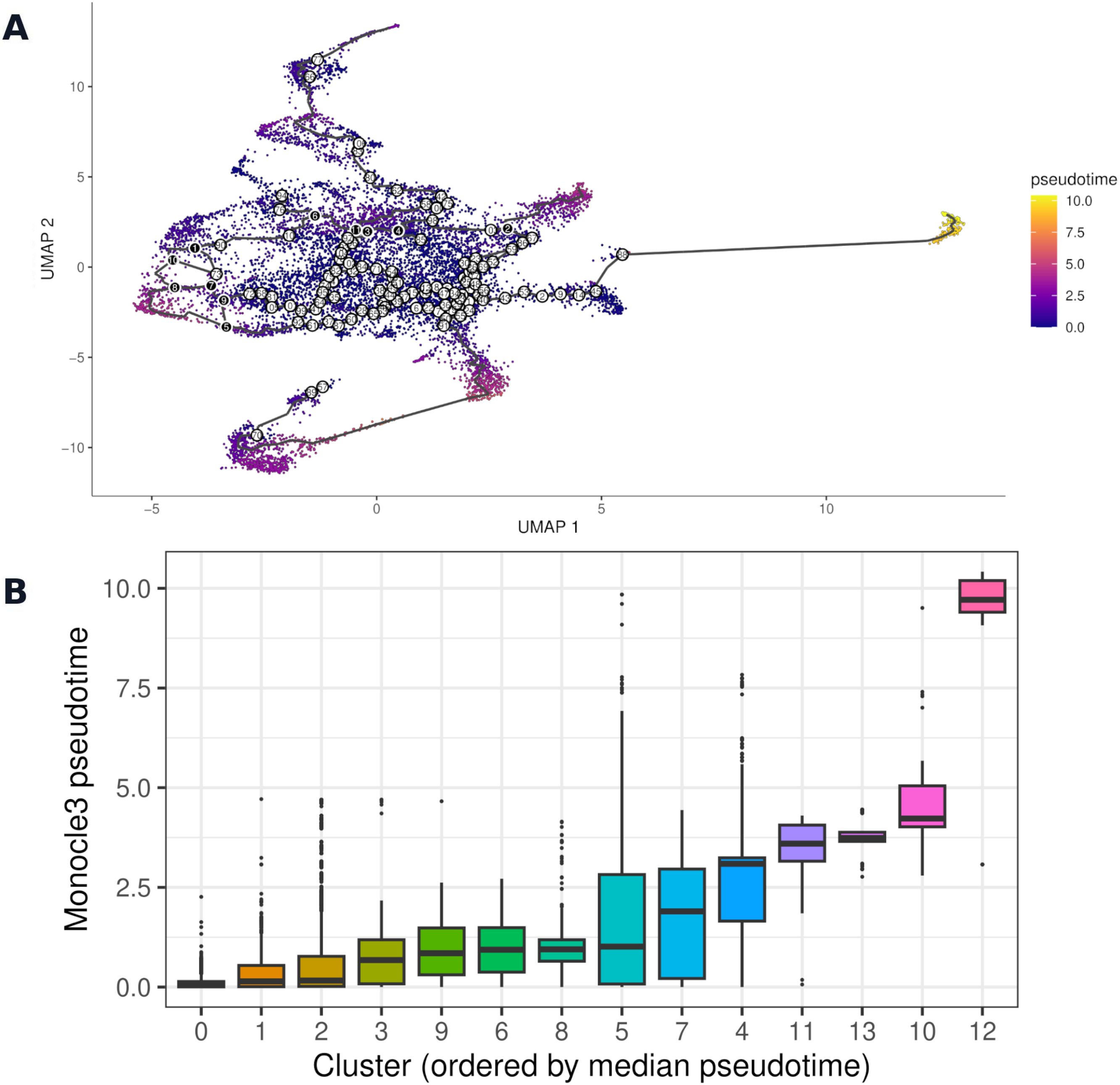

A
UMAP 2
10
5
0
−5
−10
−5
0
5
10
UMAP 1
pseudotime
10.0
7.5
5.0
2.5
0.0
1 2 3 4 5 6 7 8 9 10 11
77 66 83 80 62 42 75 58 98 85
94 76 10 90 73
97 96 84 71 54 82 32 79 74 95 35 64 41 99
72 68 81 92 61 37 87 60 28 65 63
38 51 44 39 15 13 8 47 34 6 22 7 36 50 91 55 24
30 23 26 69 52 59 86 67 25 48 56 40
43 53 2 9 14 45 88
57 89 70
B
Monocle3 pseudotime
10.0
7.5
5.0
2.5
0.0
0 1 2 3 9 6 8 5 7 4 11 13 10 12
Cluster (ordered by median pseudotime)

### Figure_Suplementar_4_Filogenia_RNase_T2.pdf

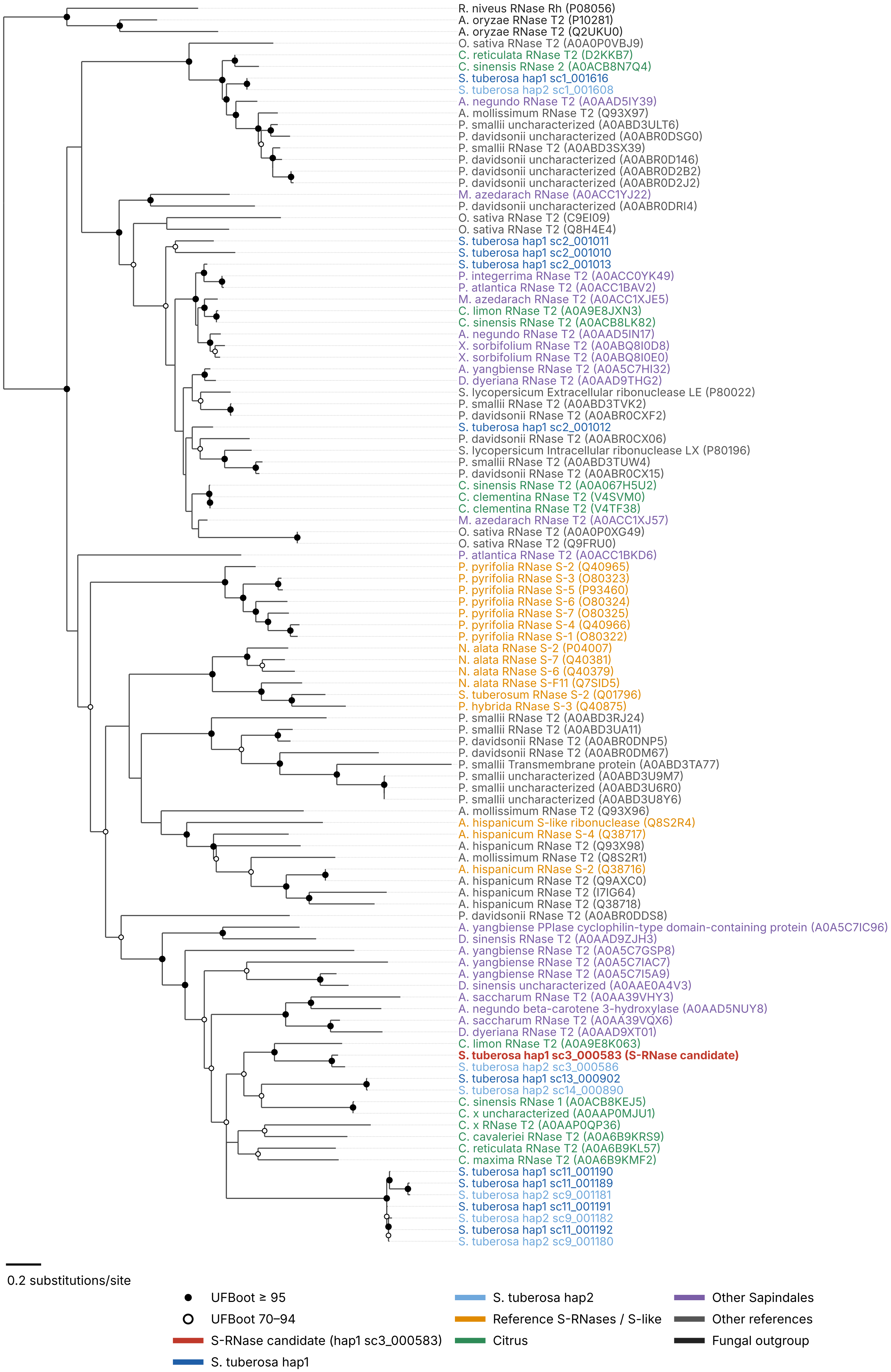

R. niveus RNase Rh (P08056)
A. oryzae RNase T2 (P10281)
A. oryzae RNase T2 (Q2UKU0)
O. sativa RNase T2 (A0A0P0VBJ9)
C. reticulata RNase T2 (D2KKB7)
C. sinensis RNase 2 (A0ACB8N7Q4)
S. tuberosa hap1 sc1_001616
S. tuberosa hap2 sc1_001608
A. negundo RNase T2 (A0AAD5IY39)
A. mollissimum RNase T2 (Q93X97)
P. smallii uncharacterized (A0ABD3ULT6)
P. davidsonii uncharacterized (A0ABR0DSG0)
P. smallii RNase T2 (A0ABD3SX39)
P. davidsonii uncharacterized (A0ABR0D146)
P. davidsonii uncharacterized (A0ABR0D2B2)
P. davidsonii uncharacterized (A0ABR0D2J2)
M. azedarach RNase (A0ACC1YJ22)
P. davidsonii uncharacterized (A0ABR0DRI4)
O. sativa RNase T2 (C9EI09)
O. sativa RNase T2 (Q8H4E4)
S. tuberosa hap1 sc2_001011
S. tuberosa hap1 sc2_001010
S. tuberosa hap1 sc2_001013
P. integerrima RNase T2 (A0ACC0YK49)
P. atlantica RNase T2 (A0ACC1BAV2)
M. azedarach RNase T2 (A0ACC1XJE5)
C. limon RNase T2 (A0A9E8JXN3)
C. sinensis RNase T2 (A0ACB8LK82)
A. negundo RNase T2 (A0AAD5IN17)
X. sorbifolium RNase T2 (A0ABQ8I0D8)
X. sorbifolium RNase T2 (A0ABQ8I0E0)
A. yangbiense RNase T2 (A0A5C7HI32)
D. dyeriana RNase T2 (A0AAD9THG2)
S. lycopersicum Extracellular ribonuclease LE (P80022)
P. smallii RNase T2 (A0ABD3TVK2)
P. davidsonii RNase T2 (A0ABR0CXF2)
S. tuberosa hap1 sc2_001012
P. davidsonii RNase T2 (A0ABR0CX06)
S. lycopersicum Intracellular ribonuclease LX (P80196)
P. smallii RNase T2 (A0ABD3TUW4)
P. davidsonii RNase T2 (A0ABR0CX15)
C. sinensis RNase T2 (A0A067H5U2)
C. clementina RNase T2 (V4SVM0)
C. clementina RNase T2 (V4TF38)
M. azedarach RNase T2 (A0ACC1XJ57)
O. sativa RNase T2 (A0A0P0XG49)
O. sativa RNase T2 (Q9FRU0)
P. atlantica RNase T2 (A0ACC1BKD6)
P. pyrifolia RNase S-2 (Q40965)
P. pyrifolia RNase S-3 (O80323)
P. pyrifolia RNase S-5 (P93460)
P. pyrifolia RNase S-6 (O80324)
P. pyrifolia RNase S-7 (O80325)
P. pyrifolia RNase S-4 (Q40966)
P. pyrifolia RNase S-1 (O80322)
N. alata RNase S-2 (P04007)
N. alata RNase S-7 (Q40381)
N. alata RNase S-6 (Q40379)
N. alata RNase S-F11 (Q7SID5)
S. tuberosum RNase S-2 (Q01796)
P. hybrida RNase S-3 (Q40875)
P. smallii RNase T2 (A0ABD3RJ24)
P. smallii RNase T2 (A0ABD3UA11)
P. davidsonii RNase T2 (A0ABR0DNP5)
P. davidsonii RNase T2 (A0ABR0DM67)
P. smallii Transmembrane protein (A0ABD3TA77)
P. smallii uncharacterized (A0ABD3U9M7)
P. smallii uncharacterized (A0ABD3U6R0)
P. smallii uncharacterized (A0ABD3U8Y6)
A. mollissimum RNase T2 (Q93X96)
A. hispanicum S-like ribonuclease (Q8S2R4)
A. hispanicum RNase S-4 (Q38717)
A. hispanicum RNase T2 (Q93X98)
A. mollissimum RNase T2 (Q8S2R1)
A. hispanicum RNase S-2 (Q38716)
A. hispanicum RNase T2 (Q9AXC0)
A. hispanicum RNase T2 (I7IG64)
A. hispanicum RNase T2 (Q38718)
P. davidsonii RNase T2 (A0ABR0DDS8)
A. yangbiense PPIase cyclophilin-type domain-containing protein (A0A5C7IC96)
D. sinensis RNase T2 (A0AAD9ZJH3)
A. yangbiense RNase T2 (A0A5C7GSP8)
A. yangbiense RNase T2 (A0A5C7IAC7)
A. yangbiense RNase T2 (A0A5C7I5A9)
D. sinensis uncharacterized (A0AAE0A4V3)
A. saccharum RNase T2 (A0AA39VHY3)
A. negundo beta-carotene 3-hydroxylase (A0AAD5NUY8)
A. saccharum RNase T2 (A0AA39VQX6)
D. dyeriana RNase T2 (A0AAD9XT01)
C. limon RNase T2 (A0A9E8K063)
**S. tuberosa hap1 sc3_000583 (S-RNase candidate)**
S. tuberosa hap2 sc3_000586
S. tuberosa hap1 sc13_000902
S. tuberosa hap2 sc14_000890
C. sinensis RNase 1 (A0ACB8KEJ5)
C. x uncharacterized (A0AAP0MJU1)
C. x RNase T2 (A0AAP0QP36)
C. cavaleriei RNase T2 (A0A6B9KRS9)
C. reticulata RNase T2 (A0A6B9KL57)
C. maxima RNase T2 (A0A6B9KMF2)
S. tuberosa hap1 sc11_001190
S. tuberosa hap1 sc11_001189
S. tuberosa hap2 sc9_001181
S. tuberosa hap1 sc11_001191
S. tuberosa hap2 sc9_001182
S. tuberosa hap1 sc11_001192
S. tuberosa hap2 sc9_001180
0.2 substitutions/site
UFBoot ≥ 95
UFBoot 70–94
S-RNase candidate (hap1 sc3_000583)
S. tuberosa hap1
S. tuberosa hap2
Reference S-RNases / S-like
Citrus
Other Sapindales
Other references
Fungal outgroup
